# Puppy raising model is associated with assistance dog graduation and behavior ratings, with the strongest advantage among college-raised dogs

**DOI:** 10.64898/2026.12.07.771755

**Authors:** Jenna F. Bryant, Theadora A. Block, Laura E.L.C. Douglas, Brenda S. Kennedy, Sarah C. Leighton, Kerri E. Rodriguez, Emily E. Bray

## Abstract

Assistance dogs help people with disabilities by performing tasks that enhance independence, yet demand outpaces supply, and long waitlists persist. How prospective assistance dogs are raised is likely key to their success, since early environmental conditions shape behavioral development across species, including traits in dogs such as fear, sociability, and trainability. However, relatively little is known about how different raising models (who raises the puppy, and in what setting) relate to assistance dog behavior and outcomes. This study examined whether three different volunteer-based raising models (community, prison, and college) were associated with assistance dog graduation, behavior ratings, and the timing and reasons for behavioral release among dogs from Canine Companions, an organization that operates all three models. Using a retrospective cohort design, we analyzed program records from 4,469 dogs born between 2017 and 2023. Mixed-effects models adjusted for sex, birth year, regional center, Labrador ancestry, alteration (sterilization) status at 1.2 years, and early rear location, with a random intercept for litter. College-raised dogs had a higher predicted probability of graduation than community-raised dogs (59% vs. 49%; OR = 1.49, 95% CI [1.14, 1.95]), while prison-raised dogs did not differ significantly from either group. Among dogs who entered professional training, both college- and prison-raised dogs received higher behavioral suitability scores on trainer evaluations than community-raised dogs (college b = 0.17, prison b = 0.14; both p = 0.003). The graduation and behavioral differences held when comparing littermates raised under different models, controlling for shared maternal and early-life factors (graduation: college OR = 1.41, 95% CI [1.05, 1.90]; behavioral suitability: prison p = 0.019, college p = 0.017). Among behaviorally released dogs, college- and prison-raised dogs had about twice the odds of puppy-stage release (i.e., before professional training) as community-raised dogs (prison OR = 2.26, 95% CI [1.24, 4.12]; college OR = 2.17, 95% CI [1.02, 4.64]). Preliminary analyses of release reasons suggested that college-raised dogs were less often released for anxiety, and prison-raised dogs were less often released for distraction but more often for inappropriate vocalization.

Collectively, our findings suggest that raising models, and particularly college programs, are associated with behavior and outcomes relevant to assistance dog success. Identifying which program features support success could help organizations strengthen all raising models, potentially reducing behavioral challenges that lead to release and improving access to assistance dogs for people with disabilities.

## 1. Introduction

Assistance dogs play a critical role for individuals with disabilities by performing trained tasks that mitigate the effects of their disability. However, demand for these dogs exceeds supply. At the end of 2025, there was a waitlist of 7,887 potential clients across all Assistance Dogs International (ADI) accredited programs, yet only 4,291 new teams were formed (Assistance Dogs International, 2026). This shortage is exacerbated by the fact that up to half of dogs who start training are not ultimately successful, with behavioral challenges accounting for most releases (Bray et al., 2019). Releases that occur later in the raising and training process also represent a greater loss of program resources (Bogaerts et al., 2019).

To address this, ongoing research seeks to identify traits associated with success, including low aggression, low fear, high trainability, and high levels of eye contact (Duffy and Serpell, 2012; MacLean and Hare, 2018; Bray et al., 2019; Hare et al., 2021; Amirhosseini et al., 2025). While we are beginning to learn how these traits are affected by dogs’ underlying genetics (Bray et al., 2021; Gnanadesikan et al., 2026; Gnanadesikan et al., In Press), an equally important next step is understanding which early environments foster desirable behaviors and discourage undesirable ones.

Early socialization through exposure to novel stimuli can shape puppies’ responsiveness to humans and environmental confidence (Howell et al., 2015), though structured socialization interventions have shown mixed long-term effects (Vaterlaws-Whiteside and Hartmann, 2017; Stolzlechner et al., 2022). Volunteer puppy raisers provide foundational skills and socialization from approximately 2 to 18 months of age, before assistance dogs enter professional training. During this time, aspects of the environment can influence both dog behavior and ultimate program success, including household demographics, the raiser’s age and prior experience, social interactions, and the dog’s exposure to stimuli (Harvey et al., 2016; Serpell and Duffy, 2016). For example, Serpell and Duffy (2016) found that less prior puppy raising experience was associated with lower guide dog success rates, whereas being raised in a household with other pets was associated with higher guide dog success rates. Specific raising practices, such as following program guidelines and seeking help when problems arise, have also been linked to better puppy behavior (Mai et al., 2021a; b), and support from the organization and other raisers can encourage these practices (Mai et al., 2020; Mai et al., 2021c).

While puppy raising programs traditionally rely on volunteer raisers in the community, recent alternative models have emerged, including raisers who are incarcerated in correctional facilities (prison model; Han et al., 2018; Hare et al., 2021) as well as student raisers who are part of a college or university club (college model; Leighton, Rodriguez, and Bray, unpublished data).

These models differ from community raising in ways that map onto the raiser characteristics and support systems described above. Specifically, college raisers are typically younger and less experienced, but club membership provides an additional support network, and dogs gain extensive exposure and socialization to busy campus environments. In contrast, prison-raised dogs have restricted access to novel environments (partly offset by rotations out of the prison for socialization), but incarcerated raisers may spend more continuous time with their dogs while engaging in structured training programs.

Some research on shelter and rescue dogs indicates positive training outcomes within prison programs (Hennessy et al., 2006; Baria-Unwalla et al., 2024; Leonardi et al., 2024), but research on how prospective assistance dogs fare in these alternative raising environments is limited. Furthermore, few studies have compared prospective assistance dogs across raising models; a notable exception is Salomons et al. (2026), who found that cognitive development from approximately 8 to 20 weeks of age did not differ between puppies raised in an intensive university-based socialization program and those raised in community homes, though program outcomes were not examined.

The purpose of the current study was to determine how alternative puppy raising models (here, prison and college models) relate to the behavior and outcomes of prospective assistance dogs as compared to the traditional community model. Canine Companions, the largest nonprofit provider of assistance dogs for people with physical disabilities in the United States (Bray et al., 2019), operates all three raising models. We compared assistance dog graduation rates, trainer-rated behavior, and the timing and reasons for behavioral release across models. Because littermates were routinely placed in different raising models, we could also compare littermates directly, accounting for shared maternal and early-life factors and much of their genetic background. We hypothesized that prison- and college-raised dogs would differ from community-raised dogs in graduation rates, behavior, release reasons, and release timing, but did not predict the direction of these differences, as each alternative model has both potential advantages and challenges relative to community raising.

## 2. Methods

### 2.1 Study cohort and design

This study employed an observational, retrospective cohort design using existing program records from Canine Companions; no animals were handled for research purposes. It was conducted as part of a larger project approved by the University of Arizona Institutional Animal Care and Use Committee (protocol 2025-1408).

Our sample selection is detailed in Figure 1. To construct the sample, we first pulled archival records for all Canine Companions dogs with a program outcome who were born between 2017 and 2023 (n = 5,493). We selected 2017 as the start year because it was the first year in which all three models were operating at sufficient scale for comparison, and 2023 as the end year because it was the most recent year in which almost all dogs had known program outcomes. All Canine Companions puppy raisers, regardless of raising model, complete an orientation; receive a manual, puppy starter kit, online resources, and ongoing staff support; attend puppy training classes at least monthly; and are expected to teach basic obedience and expose the dog to a variety of developmentally appropriate events, environments, and stimuli. Raising models differ primarily in who raises the puppy and in what setting. We classified dogs by raising model using the following definitions, removing dogs who only partially met the criteria for the alternative models:

**Figure 1.**
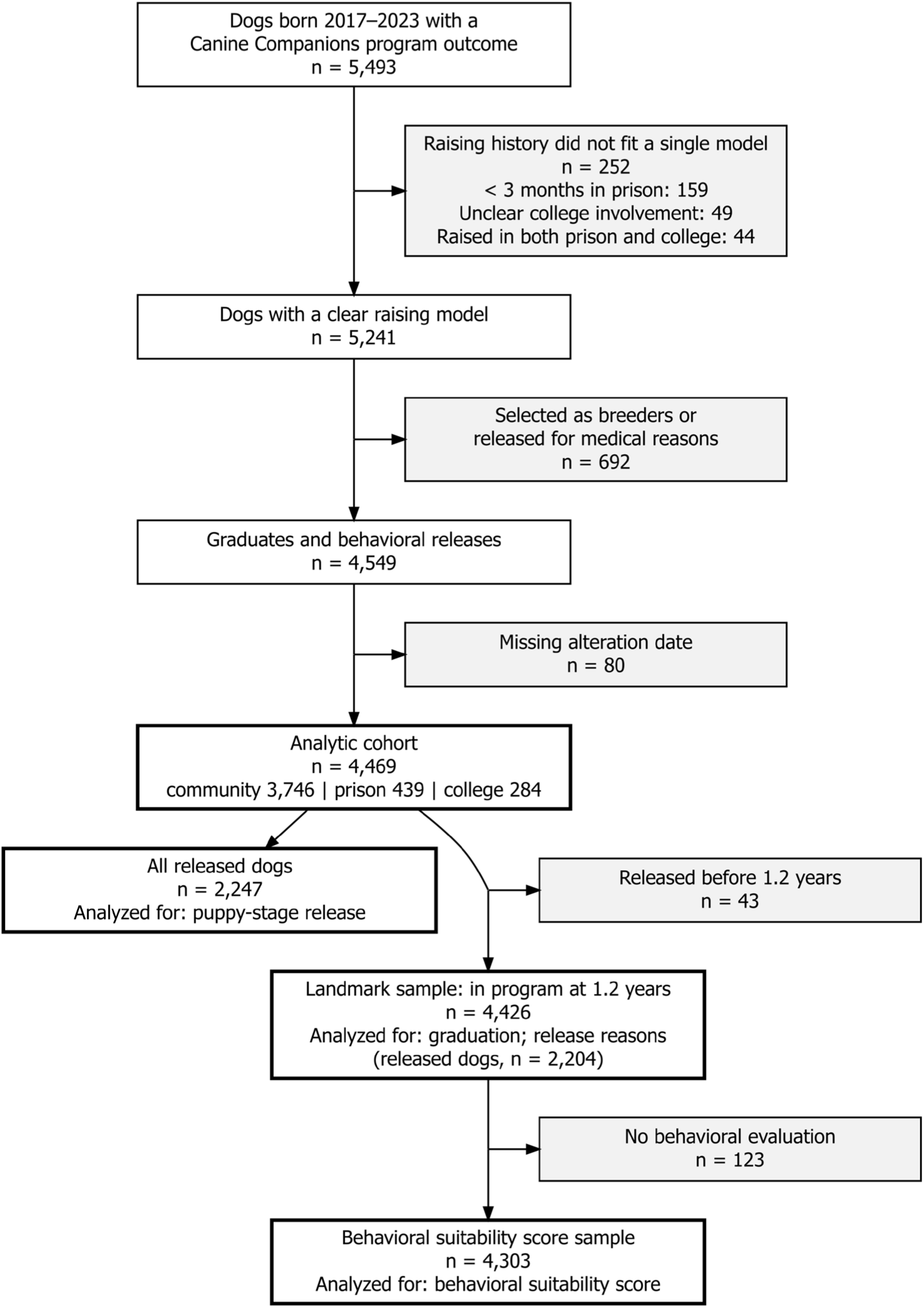
Flow chart of sample selection. Dogs born 2017–2023 with a Canine Companions program outcome were excluded sequentially for the reasons shown. The resulting analytic cohort (n = 4,469) was analyzed descriptively and was the source of all modeling samples: the graduation model analyzed dogs still in the program at 1.2 years (landmark sample; n = 4,426); the release-reasons models analyzed released dogs in the landmark sample (n = 2,204); the behavioral suitability model analyzed landmark-sample dogs with a behavioral evaluation (n = 4,303); and the puppy-stage release model analyzed all released dogs (n = 2,247).

#### Community-raised (traditional model)

This model is the most widely used by Canine Companions, whereby volunteers in the community raise a dog within their homes and socialize the dog to the activities of daily life, such as shopping trips, workplaces, and other public places, until the dog returns to the training center to enter professional training.

#### Prison-raised (alternative model)

In this model, incarcerated individuals in a correctional facility raise a dog as part of a Canine Companions-affiliated program. Dogs live full-time in the prison setting and may accompany their raiser to various activities within the prison, as appropriate; for example, attending classes, going to the library or cafeteria, exercising, or going to places of worship. By design, all prison-raised dogs spend some time with a non-incarcerated volunteer in order to receive necessary socialization, so we used Canine Companions’ operational definition, classifying dogs as prison-raised if they spent 3 months or more in a prison environment. We excluded dogs who spent more than zero days but less than 3 months in a prison environment, as their raising history did not fit any single raising model (n = 159 excluded).

#### College-raised (alternative model)

In this model, students at colleges or universities raise a dog as part of a Canine Companions-affiliated club dedicated to raising and supporting future assistance dogs. Dogs are often regularly brought to campus and have ample access to campus buildings and socialization opportunities, though not every student raiser resides on campus or is allowed to bring the dog to classes. Dogs were dropped from the study if, to the best of our knowledge, any of the following conditions were met: raised by a student who was not an active member of a college club, raised by a non-student college member (e.g., faculty or staff), raised within a club without any campus access, or there was incomplete information around college involvement (n = 49 excluded).

In some cases, dogs were co-raised by participants from college and prison programs. These dogs were excluded because they could not be assigned to a single raising model (n = 44 excluded).

Nearly all college- and prison-raised dogs (100% and 98%, respectively) had at least one community-raised littermate. Canine Companions typically assigns puppies to raisers (and thus raising models) between 3 and 8 weeks of age, occasionally accounting for preferences for sex or coat color, but not based on temperament or behavioral assessment. Sex was included as a covariate in all models. Coat color was similarly distributed across raising models (golden: 4%, 4%, and 3%; black: 29%, 34%, and 29%; yellow: 67%, 62%, and 68% for community-, prison-, and college-raised dogs, respectively). Coat color was not included as a covariate because it is largely determined by breed composition, which was modeled directly as percent Labrador ancestry.

##### 2.1.1 Additional exclusions and analytic sample

Because our primary outcome was a dog’s final program status (released for behavioral reasons or graduated as an assistance dog), we excluded dogs selected as breeders or released for medical reasons (n = 692 excluded; Figure 1). The proportion excluded did not differ significantly across raising models (community 13.3%, prison 13.0%, college 12.6%; χ²(2) = 0.13, p = 0.94).

Finally, we excluded dogs missing an alteration date (n = 80), which was required for the alteration covariate (altered vs. not yet altered at 1.2 years) in our models of graduation, behavioral suitability score, and release reasons (Section 2.5.1). Because Canine Companions alters virtually all dogs not selected as breeders before they leave the program, these dogs were almost certainly altered, and the missing dates reflect incomplete data rather than an absence of alteration. Missing dates were more common among released than graduated dogs (3.1% vs. 0.4%) and among community-raised dogs, so we repeated the graduation model with these dogs included and without the alteration covariate (Table S1). For consistency, all analyses stemmed from this analytic cohort, including the puppy-stage release model, which did not require alteration data.

After all exclusions, the final sample consisted of 4,469 dogs (3,746 community-raised, 439 prison-raised, and 284 college-raised) from six U.S. regional training centers. Regional centers were de-identified and referred to as Regions A–F for all models. Dogs were Labrador retrievers, golden retrievers, and Labrador/golden crosses, with breed composition quantified as percent Labrador retriever ancestry. Most dogs (n = 3,838) were whelped and reared to 8 weeks of age in the homes of volunteer breeder caretakers (BC); 591 were whelped and reared at the Canine Early Development Center (CEDC), a professionally staffed facility at Canine Companions headquarters in Santa Rosa, California; and 40 were acquired from outside breeders or other assistance dog organizations. Sex, birth year, regional center, early rear location, age at alteration, alteration status at 1.2 years, and breed composition are reported by raising model in Table 1.

**Table 1.** Sample characteristics by raising model (n = 4,469)

| **Characteristic** | **Overall**<br>n = 4,469<sup>1</sup> | **Community**<br>n = 3,746<sup>1</sup> | **Prison**<br>n = 439<sup>1</sup> | **College**<br>n = 284<sup>1</sup> | **p-value**<sup>2</sup> |
|---|---|---|---|---|---|
| **Sex** |  |  |  |  | <0.001 |
| Female | 2,072 (46%) | 1,810 (48%) | 137 (31%) | 125 (44%) |  |
| Male | 2,397 (54%) | 1,936 (52%) | 302 (69%) | 159 (56%) |  |
| **Birth year** |  |  |  |  | <0.001 |
| 2017 | 733 (16%) | 643 (17%) | 62 (14%) | 28 (9.9%) |  |
| 2018 | 596 (13%) | 501 (13%) | 58 (13%) | 37 (13%) |  |
| 2019 | 605 (14%) | 510 (14%) | 52 (12%) | 43 (15%) |  |
| 2020 | 557 (12%) | 483 (13%) | 43 (9.8%) | 31 (11%) |  |
| 2021 | 634 (14%) | 544 (15%) | 62 (14%) | 28 (9.9%) |  |
| 2022 | 768 (17%) | 631 (17%) | 72 (16%) | 65 (23%) |  |
| 2023 | 576 (13%) | 434 (12%) | 90 (21%) | 52 (18%) |  |
| **Regional center** |  |  |  |  | <0.001 |
| Region A | 898 (20%) | 748 (20%) | 142 (32%) | 8 (2.8%) |  |
| Region B | 702 (16%) | 676 (18%) | 0 (0%) | 26 (9.2%) |  |
| Region C | 727 (16%) | 663 (18%) | 0 (0%) | 64 (23%) |  |
| Region D | 493 (11%) | 357 (9.5%) | 76 (17%) | 60 (21%) |  |
| Region E | 721 (16%) | 507 (14%) | 133 (30%) | 81 (29%) |  |
| Region F | 928 (21%) | 795 (21%) | 88 (20%) | 45 (16%) |  |
| **Early rear location** |  |  |  |  | 0.295 |
| Breeder caretaker | 3,838 (86%) | 3,225 (86%) | 372 (85%) | 241 (85%) |  |
| Canine Early Development Center | 591 (13%) | 484 (13%) | 64 (15%) | 43 (15%) |  |
| Other | 40 (0.9%) | 37 (1.0%) | 3 (0.7%) | 0 (0%) |  |
| **Age at alteration (years)** | 1.3 (0.5) | 1.3 (0.5) | 1.3 (0.4) | 1.2 (0.4) | <0.001 |
| **Altered by 1.2 years<sup>3</sup>** |  |  |  |  | <0.001 |
| Yes | 2,141 (48%) | 1,740 (47%) | 230 (53%) | 171 (61%) |  |
| No | 2,285 (52%) | 1,972 (53%) | 205 (47%) | 108 (39%) |  |
| **Labrador ancestry (%)** | 78.4 (26.3) | 78.3 (26.4) | 79.7 (26.3) | 77.7 (25.1) | 0.517 |

<sup>1</sup>n (%); Mean (SD)
<sup>2</sup>Pearson's Chi-squared test; Pearson's Chi-squared test with simulated p-value (based on 10,000 replicates); One-way analysis of means
<sup>3</sup>Shown for dogs still in the program at that age (n = 4,426); see Section 2.5.1.

Analyses using the alteration covariate (graduation, behavioral suitability score, and release reasons) were further restricted to dogs still in the program at 1.2 years of age (hereafter, the landmark sample; n = 4,426), which excluded 43 dogs released before that age (Section 2.5.1). The behavioral suitability score analysis additionally excluded 123 dogs without a behavioral evaluation (n = 4,303).

Prior to analysis, the authors consulted years of internal records to identify missing information and complete the dataset to the extent possible (J.F.B., E.E.B., T.A.B., L.E.L.C.D.: raising model, alteration dates, and matriculation dates; E.E.B., T.A.B., and L.E.L.C.D.: release reasons).

### 2.2 Graduation outcomes

Graduation outcome was a binary variable: release (released from the program for behavioral reasons) or graduation (successful placement as an assistance dog for at least one year in one of five roles). Released dogs included those released for behavioral reasons alone or for combined medical and behavioral reasons; dogs released solely for medical reasons were excluded.

Assistance dog roles were defined as: facility dogs (partnered with handlers working in health care, educational, or criminal justice settings), hearing dogs (partnered with those who are d/Deaf or hard of hearing), service dogs for posttraumatic stress disorder (PTSD; partnered with veterans with PTSD), service dogs (partnered with adults who have a physical disability), and service dogs with a facilitator (partnered with a client with assistance from a caregiver).

### 2.3 Behavioral suitability score

After approximately one month of professional training, trainers completed a standardized behavioral evaluation for each dog using a modified version of the Behavior Checklist (International Working Dog Association, 2024; Hilby et al., 2025). Trainers rated each dog on 41 behaviors using a frequency/intensity scale from 0 to 4. We summarized these ratings using a principal component analysis developed for Canine Companions’ behavioral estimated breeding values, based on all evaluations completed before March 31, 2023 (n = 10,406 dogs born 2005– 2021, one evaluation per dog). Items missing for more than 20% of dogs were excluded (n = 19), leaving 22 items; remaining missing ratings were imputed with item medians, and each item was normalized (ordered quantile transformation) and standardized before analysis. We used the first principal component (PC1; 20.3% of variance), reversed in sign so that higher values indicated more desirable behavior, hereafter referred to as the behavioral suitability score. Scores for dogs evaluated after March 31, 2023 were calculated by applying the same preprocessing and loadings. Higher scores reflected greater responsiveness and lower levels of excitability, distraction (by dogs and by other stimuli), energy level, and active stress. As expected, scores in the analytic cohort were higher (more favorable) among graduates than released dogs (mean = 0.38 vs. −0.42).

### 2.4 Release stage and reasons

For all released dogs, release stage was coded as puppy-stage release (released during puppy raising, before matriculating into professional training) or professional training-stage release. Puppy-stage release was uncommon: 128 of 2,247 released dogs (5.7%) were released before matriculation (n_community_ = 97, n_prison_ = 20, n_college_ = 11).

At the time that a dog was behaviorally released, staff completed an end-of-training (EOT) evaluation, recording at least one reason for release from a list of 14 standard categories (dogs could be assigned more than one reason). The five most frequently recorded reasons among released dogs in the landmark sample (n = 2,204) were fear (32.2%), anxiety (23.9%), impulse control (20.2%), inappropriate vocalization (19.7%), and distraction (18.7%). In Canine Companions’ evaluator guidelines, fear is defined as a reaction in the moment to a specific stimulus (e.g., strangers, dogs, children, traffic, noises, or surfaces such as slippery floors, gratings, or stairs), whereas anxiety reflects a more general state of tension whose immediate cause may not be apparent (e.g., generalized anxiety, anxiety in public, or separation anxiety). Impulse control refers to reacting impulsively (e.g., jumping, lunging toward a distraction, or forging on leash even when no distractions are present), whereas distraction refers to attention being drawn away (e.g., by dogs or other stimuli). Inappropriate vocalization covers vocalizing (e.g., barking and/or whining) in inappropriate contexts, excluding growling during resource guarding or aggressive episodes, which is classified as aggression. For analysis, each released dog received a binary score for each of the five categories (1 = indicated as a reason for release, 0 = not indicated).

### 2.5 Statistical analysis

All analyses were performed in R (version 4.5.0). Binary outcomes were analyzed with mixed-effects logistic regression and the behavioral suitability score with linear mixed models, fit using the lme4 package (with lmerTest for p-values in linear models) and the BOBYQA (Bound Optimization BY Quadratic Approximation) optimizer to aid convergence. All mixed models included raising model as the main predictor and a random intercept for litter to account for non-independence among littermates. Covariates were sex, birth year, regional center (the six training centers, de-identified as Regions A–F; all prison and college dogs were credited to the region in which their institution was located), Labrador ancestry (0% = golden retriever, 100% = Labrador retriever), early rear location (breeder caretaker, CEDC, or other), and, where applicable, alteration status at 1.2 years (Section 2.5.1). Birth year was entered as a categorical variable.

Continuous predictors were standardized, so odds ratios for these variables reflect per-SD effects. For each model, we calculated predicted values (probabilities for binary outcomes, scores for behavioral suitability) for each raising model by setting every dog in the sample to that raising model in turn and averaging the predictions, for a typical litter (random effect set to zero), using the marginaleffects package. Within-litter graduation models used conditional logistic regression (survival package; Section 2.5.5). In the graduation and behavioral suitability models, overall effects of multi-level covariates (birth year, regional center, early rear location) were tested with likelihood-ratio tests.

Labrador ancestry was entered as a linear term unless a quadratic term significantly improved model fit (likelihood-ratio test, p < 0.05). A quadratic term was retained only for the behavioral suitability model (χ²(1) = 4.53, p = 0.033); it was not supported for graduation (χ²(1) = 3.08, p = 0.079), puppy-stage release (χ²(1) = 1.34, p = 0.25), or release reasons (tested on fear, the most common reason; χ²(1) = 0.07, p = 0.78). Raising-model estimates were similar when the alternative specification was used for graduation and behavioral suitability. Within-litter models used a linear term, as Labrador ancestry varied within only 8% of split litters.

#### 2.5.1 Alteration timing and the landmark approach

Given that alteration timing may affect behavior and outcomes (Zlotnick et al., 2019; Marvel, 2022), we adjusted for it in our models. In this population, however, alteration timing is partly a consequence of outcome: Canine Companions requires released dogs to be altered before leaving their care, which often occurs after the release is recorded, so many alterations follow the release decision. Among released dogs altered after 1.2 years of age, 58% were altered either after their recorded release date (29%) or within the 30 days before it (29%). Graduate dogs are also altered before placement, but typically many months earlier (median 316 days before graduation); only 0.2% were altered within 30 days of graduating or later. Modeling age at alteration directly would therefore introduce reverse causation. Classifying dogs by whether they were altered more than 30 days before their outcome would not resolve this, because such a window is defined relative to the outcome date: nearly all graduates (99.8%) would meet it, so the covariate would largely reflect outcome itself, and dogs remaining in the program longer would have more opportunity to meet it. To avoid these problems, we used a landmark approach (Dafni, 2011): we restricted the graduation, behavioral suitability, and release-reason analyses to dogs still in the program at 1.2 years of age (the landmark sample; Section 2.1.1) and adjusted for alteration status at that age (altered vs. not yet altered). Alteration status at the landmark (1.2 years of age) was almost always determined before any later release decision; only one of 2,141 dogs classified as altered by 1.2 years was altered within 30 days of its outcome. This restriction excluded 43 dogs released before 1.2 years (community 0.9%, prison 0.9%, college 1.8% of dogs; Fisher’s exact test p = 0.33).

We chose 1.2 years because it falls between the two peaks in the distribution of alteration age (approximately 1.0 and 1.8 years; Figure S1), precedes most release decisions, and precedes matriculation into professional training (mean age approximately 1.6 years). To assess sensitivity to this choice, we repeated the graduation analysis at landmark ages from 1.0 to 1.4 years (Table S2). The landmark restriction and alteration covariate were applied to the graduation, behavioral suitability, and release-reason models; the puppy-stage release model included all released dogs and no alteration covariate. Restricting to dogs still in the program at 1.2 years would have excluded about a third of puppy-stage releases (41 of 128), and an alteration measure defined for all released dogs would largely reflect the release itself, because most puppy-stage releases (59%) were altered after, or within the 30 days before, their release.

#### 2.5.2 Graduation

We modeled graduation (graduated vs. released) with a mixed-effects logistic regression including raising model (reference: community) and the covariates described in Section 2.5, among dogs still in the program at 1.2 years (n = 4,426 dogs from 777 litters; Section 2.5.1). We report odds ratios with 95% confidence intervals and predicted probabilities of graduation for each raising model (Section 2.5). Pairwise differences in predicted probability among the three raising models were tested with Bonferroni correction for three comparisons. Age at matriculation into professional training was not included as a covariate because it is undefined for dogs who never entered professional training; adjusting for it would have excluded the puppy-stage releases most relevant to raising model. In a secondary model restricted to dogs with a recorded matriculation date (n = 4,341), age at matriculation was not associated with graduation (OR = 0.98 per SD, 95% CI [0.87, 1.11], p = 0.79), and a quadratic term did not improve fit (χ²(1) = 0.11, p = 0.74). We assessed robustness to alternative specifications by refitting the model without the alteration covariate, adding back the 80 dogs missing alteration dates (without the alteration covariate), and modeling Labrador ancestry with a quadratic term (Table S1).

#### 2.5.3 Behavioral suitability

We modeled the behavioral suitability score with a linear mixed model including raising model (reference: community) and the covariates described in Section 2.5, with Labrador ancestry entered as a quadratic term. The sample included dogs in the landmark sample with a behavioral evaluation (n = 4,303 from 776 litters). We report model coefficients with 95% confidence intervals and predicted scores for each raising model (Section 2.5), with pairwise differences tested using Bonferroni correction for three comparisons.

Behavioral evaluations were missing for 123 dogs in the landmark sample (2.8%), almost all of whom were released (n = 113) before evaluation, most during puppy raising (n = 86). Among released dogs, evaluations were missing more often for prison-raised (9.6%) and college-raised (7.0%) than community-raised dogs (4.5%). Because dogs released before evaluation are likely to have had less favorable behavior, excluding them could bias raising-model comparisons in favor of prison- and college-raised dogs. We therefore conducted a tipping-point analysis, assigning all dogs with missing scores progressively poorer values (the median, 25th percentile, and 10th percentile of evaluated released dogs, the lowest observed score, and the lowest observed score minus 1 SD) and refitting the model at each value.

#### 2.5.4 Release stage and release reasons

Among all released dogs (n = 2,247 from 709 litters), we modeled release stage (puppy-stage vs. professional training-stage release; Section 2.4) with a mixed-effects logistic regression including raising model (reference: community) and the covariates described in Section 2.5. This model included all released dogs and no alteration covariate (Section 2.5.1). As a sensitivity analysis, we refit the model among released dogs still in the program at 1.2 years (n = 2,204), adding alteration status at that age. Predicted probabilities for each raising model were calculated for a typical litter (Section 2.5).

Each of the five most common release reasons (fear, anxiety, impulse control, inappropriate vocalization, and distraction) was modeled separately with a mixed-effects logistic regression including raising model, the covariates described in Section 2.5, and alteration status at 1.2 years, among released dogs still in the program at 1.2 years (n = 2,204 from 707 litters; Section 2.5.1). Each reason was treated as a pre-specified outcome, and we report uncorrected p-values. To assess robustness to multiple testing, we also applied a Benjamini–Hochberg correction across the 10 raising-model contrasts (five reasons × two contrasts). As a sensitivity analysis, we refit the five models among all released dogs (n = 2,247), including the 43 released before 1.2 years; these models necessarily omitted the alteration covariate.

#### 2.5.5 Within-litter analyses

Because puppies were assigned to raising models between 3 and 8 weeks of age, and most college- and prison-raised dogs had community-raised littermates (Section 2.1), we could compare littermates raised under different models. These analyses used split litters in the landmark sample (those with dogs in more than one raising model; 450 litters, n = 2,857 dogs). Littermates share a dam, birth year, prenatal and maternal environment, and early rear location, so within-litter comparisons control for these factors by design. Because 28% of split litters had multiple sires, littermates could be full or half siblings; Labrador ancestry, which varied within 8% of split litters, was therefore included as a covariate.

Graduation was modeled with conditional logistic regression, with litter as the stratum, so that only litters with mixed outcomes (at least one graduate and one released dog; 402 of 450) contributed information. The behavioral suitability score was modeled with a linear model including litter as a fixed effect, among split-litter dogs with an evaluation (n = 2,769). Both models adjusted for sex, alteration status at 1.2 years, Labrador ancestry, and regional center, since littermates were commonly trained at different centers (98% of split litters spanned more than one region). However, dogs are credited to the region in which they were raised, and prison and college programs are unevenly distributed across regions (for example, two regions have no prison programs; Table 1), so within litters regional center is partly associated with raising model, and adjusting for it could absorb part of the raising-model difference. We therefore also fit models without regional center as a sensitivity analysis. Release stage and release reasons were not analyzed within litters, because too few split litters contained released dogs from more than one raising model to support these comparisons.

## 3. Results

### 3.1 Graduation

Unadjusted graduation rates were 58% for college-, 52% for prison-, and 49% for community-raised dogs (χ²(2) = 9.80, p = 0.007; Table S3). After adjustment for covariates, college-raised dogs had a significantly higher predicted probability of graduation than community-raised dogs (58.6% vs. 49.3%; Bonferroni-corrected p = 0.009; Figure 2A), corresponding to higher odds of graduation (b = 0.40, SE = 0.14, z = 2.90, p = 0.004; OR = 1.49, 95% CI [1.14, 1.95]; Table 2).

**Figure 2.**
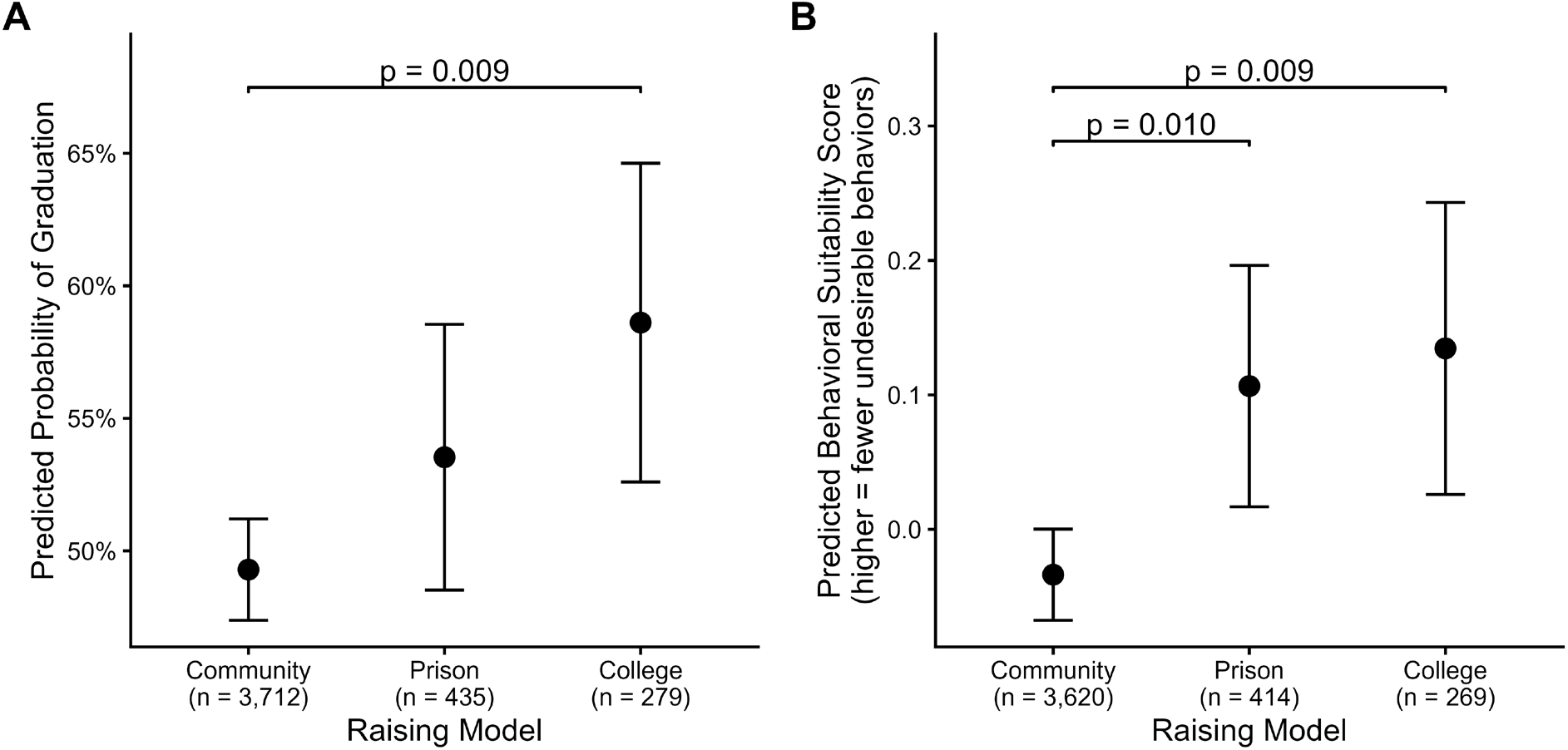
Predicted graduation and behavioral suitability by raising model. (A) Predicted probability of graduation among dogs still in the program at 1.2 years (n = 4,426); the y-axis does not start at 0. (B) Predicted behavioral suitability score (higher values indicate fewer undesirable behaviors) among evaluated dogs still in the program at 1.2 years (n = 4,303). Predictions are from mixed-effects models adjusted for sex, birth year, regional center, alteration by 1.2 years, Labrador ancestry, and early rear location, with a random intercept for litter. They were calculated by assigning every dog to each raising model in turn and averaging, for a typical litter (random effect set to zero). Error bars show 95% CIs. Brackets show significant pairwise comparisons (Bonferroni-corrected for three comparisons).

**Table 2.** Associations between raising model and graduation, behavioral suitability, and puppy-stage release (reference: community-raised)

|  |  | **Full sample** |  |  |  | **Within litter** |  |  |
| **Outcome** | **Contrast** | **Estimate** | **95% CI** | **p** | **p (Bonferroni)** | **Estimate** | **95% CI** | **p** |
|---|---|---|---|---|---|---|---|---|
| Graduation (OR) | Prison vs. Community | 1.20 | [0.96, 1.50] | 0.113 | 0.336 | 1.25 | [0.97, 1.61] | 0.083 |
|  | **College vs. Community** | **1.49** | **[1.14, 1.95]** | **0.004** | **0.009** | **1.41** | **[1.05, 1.90]** | **0.021** |
| Behavioral suitability (b) | **Prison vs. Community** | **0.14** | **[0.05, 0.23]** | **0.003** | **0.010** | **0.12** | **[0.02, 0.23]** | **0.019** |
|  | **College vs. Community** | **0.17** | **[0.06, 0.28]** | **0.003** | **0.009** | **0.15** | **[0.03, 0.27]** | **0.017** |
| Puppy-stage release (OR) | **Prison vs. Community** | **2.26** | **[1.24, 4.12]** | **0.008** | — | — | — | — |
|  | **College vs. Community** | **2.17** | **[1.02, 4.64]** | **0.045** | — | — | — | — |

Graduation and puppy-stage release estimates are odds ratios (OR > 1 = higher odds than community-raised dogs). Behavioral suitability estimates are model coefficients (positive values indicate fewer undesirable behaviors than community-raised dogs).
Full sample: graduation, n = 4,426; behavioral suitability, n = 4,303 (dogs still in the program at 1.2 years); puppy-stage release, n = 2,247 released dogs. All models include a random intercept for litter; full models in Tables S4, S5, and S7.
Within litter: comparisons among littermates in 450 litters split across raising models (graduation: conditional logistic regression, n = 2,857; behavioral suitability: linear model with litter fixed effects, n = 2,769), adjusted for sex, alteration by 1.2 years, Labrador ancestry, and regional center. Not estimated for puppy-stage release (Section 2.5.5); models without regional center in Table S8.
p: model coefficient p-value (uncorrected). p (Bonferroni): pairwise comparison of predicted values, corrected for three comparisons, reported for the primary outcomes (graduation, behavioral suitability). Puppy-stage release was a pre-specified comparison. Release-reason results are shown in Figure 4.
Bold: p < 0.05 (Bonferroni-corrected where shown).

Prison-raised dogs were intermediate (53.5%) and did not differ significantly from community-raised dogs (b = 0.18, SE = 0.11, z = 1.58, p = 0.11; OR = 1.20, 95% CI [0.96, 1.50]; Bonferroni-corrected p = 0.34) or from college-raised dogs (Bonferroni-corrected p = 0.59).

Among covariates, greater Labrador ancestry (OR = 1.41 per SD [26 percentage points], 95% CI [1.30, 1.52], *p* < 0.001) and alteration by 1.2 years (OR = 1.66, 95% CI [1.40, 1.97], *p* < 0.001) were associated with higher odds of graduation. Graduation also varied by birth year (χ²(6) = 25.31, p < 0.001) and regional center (χ²(5) = 46.37, p < 0.001), whereas sex (OR = 0.90, 95% CI [0.77, 1.06], p = 0.21) and early rear location (χ²(2) = 3.22, p = 0.20) were not associated with graduation. Litter accounted for approximately 10% of the variance in graduation outcomes (ICC = 0.097), indicating modest clustering within litters. All model terms are shown in Table S4.

We then performed a series of robustness checks. The college–community difference held across alternative specifications (OR = 1.49–1.55, all p ≤ 0.004), including models without the alteration covariate, with dogs missing alteration dates added back, and with a quadratic term for Labrador ancestry (Table S1); the prison estimate was also similar across specifications (OR = 1.19–1.20, p = 0.10–0.13). Results were also insensitive to the choice of landmark age: across landmarks from 1.0 to 1.4 years (Table S2), college-raised dogs had consistently higher odds of graduation than community-raised dogs (OR = 1.46–1.53, all p ≤ 0.006), while the prison estimate remained non-significant (OR = 1.20–1.22, p = 0.08–0.11).

### 3.2 Behavioral suitability

After adjustment for covariates, both prison- and college-raised dogs had significantly higher (i.e., more desirable) predicted behavioral suitability scores than community-raised dogs (predicted scores: community −0.03, prison 0.11, college 0.13; Figure 2B; Table 2). Prison-raised dogs scored 0.14 higher than community-raised dogs (b = 0.14, SE = 0.05, *t* = 2.94, *p* = 0.003; 95% CI [0.05, 0.23]; Bonferroni-corrected p = 0.010), and college-raised dogs scored 0.17 higher (b = 0.17, SE = 0.06, *t* = 2.97, *p* = 0.003; 95% CI [0.06, 0.28]; Bonferroni-corrected p = 0.009). Prison- and college-raised dogs did not differ from each other (Bonferroni-corrected p = 1.00).

Among covariates, dogs altered by 1.2 years had higher behavioral suitability scores (b = 0.19, 95% CI [0.12, 0.26], *p* < 0.001), as did dogs with greater Labrador ancestry, with diminishing gains at higher levels (linear b = 0.12, *p* < 0.001; quadratic b = −0.03, *p* = 0.034). Scores also varied by birth year (χ²(6) = 88.27, p < 0.001), being lower for dogs born from 2020 onward than in 2017, by regional center (χ²(5) = 53.60, p < 0.001), and by early rear location (χ²(2) = 16.73, p < 0.001), with lower scores among the 39 dogs acquired from outside sources (b = −0.59, 95% CI [−0.88, −0.30]). Litter accounted for approximately 8% of the variance (ICC = 0.083). All model effects are shown in Table S5.

Because missing evaluations were more common in prison- and college-raised dogs (Section 2.5.3), we performed a tipping-point analysis (Table S6). Both advantages remained significant when missing dogs were assigned scores as low as the 10th percentile of evaluated released dogs (prison *p* = 0.047, college *p* = 0.009), losing significance only in the highly implausible scenario in which all 123 missing dogs were assigned the worst observed score or lower (prison *p* = 0.52, college *p* = 0.075).

### 3.3 Release stage and release reasons

Compared with community-raised dogs, prison- and college-raised dogs had about twice the odds of puppy-stage release (prison OR = 2.26, 95% CI [1.24, 4.12], *p* = 0.008; college OR = 2.17, 95% CI [1.02, 4.64], *p* = 0.045; Table 2). Predicted probabilities of puppy-stage release for a typical litter were 3.2% for community-, 6.7% for prison-, and 6.5% for college-raised dogs (Figure 3). Of note, the college estimate was imprecise due to the small number of college-raised puppy-stage releases (n = 11). The full model is shown in Table S7. When the model was restricted to released dogs still in the program at 1.2 years and adjusted for alteration status at that age, the estimates were similar or larger (prison OR = 2.78, 95% CI [0.99, 7.85]; college OR = 2.53, 95% CI [0.62, 10.4]), although less precise given fewer puppy-stage releases (n = 87).

**Figure 3.**
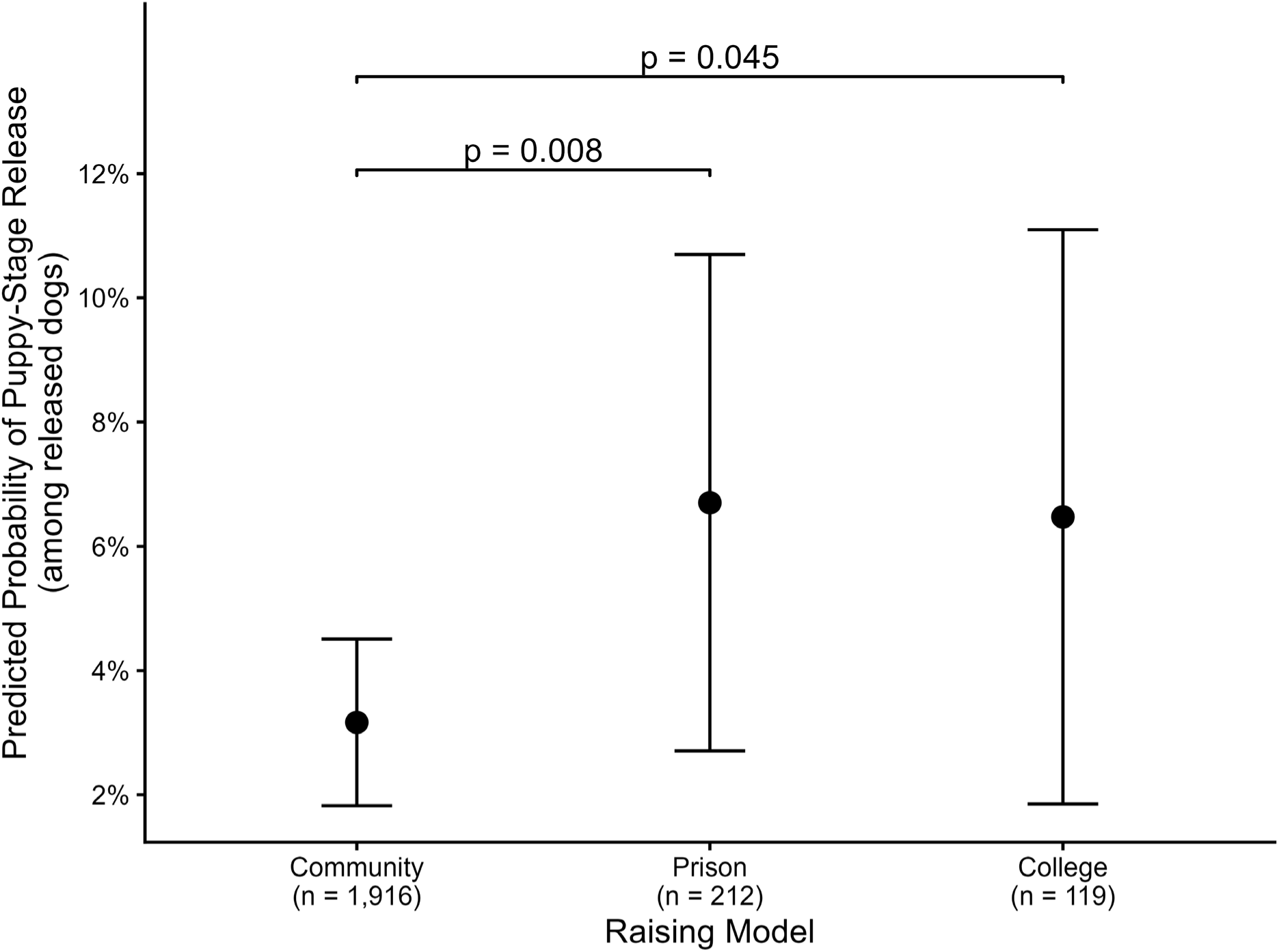
Predicted probability that a released dog was released during puppy raising (vs. later in training), by raising model (n = 2,247 released dogs). Predictions are from a mixed-effects model adjusted for sex, birth year, regional center, Labrador ancestry, and early rear location, with a random intercept for litter, calculated by assigning every dog to each raising model in turn and averaging, for a typical litter (random effect set to zero). Error bars show 95% CIs. Brackets show p-values for the model odds ratios vs. community-raised dogs (prison OR = 2.26; college OR = 2.17), uncorrected, as this was a pre-specified comparison; overlap of the 95% CIs does not indicate the absence of an odds-ratio difference.

Some release reasons also differed by raising model among released dogs in the landmark sample (n = 2,204; Figure 4). College-raised dogs were less often released for anxiety than community-raised dogs (OR = 0.55, 95% CI [0.32, 0.94], p = 0.029), and prison-raised dogs were less often released for distraction (OR = 0.51, 95% CI [0.29, 0.87], p = 0.015) but more often released for inappropriate vocalization (OR = 1.54, 95% CI [1.07, 2.21], p = 0.021). No other contrasts were significant. These three effects were borderline after Benjamini–Hochberg correction across the 10 contrasts (adjusted p = 0.097), and similar when all released dogs were included (n = 2,247, adding back the 43 released before 1.2 years and dropping the alteration covariate; anxiety, college OR = 0.51; distraction, prison OR = 0.50; inappropriate vocalization, prison OR = 1.56; adjusted p = 0.060 for each).

**Figure 4.**
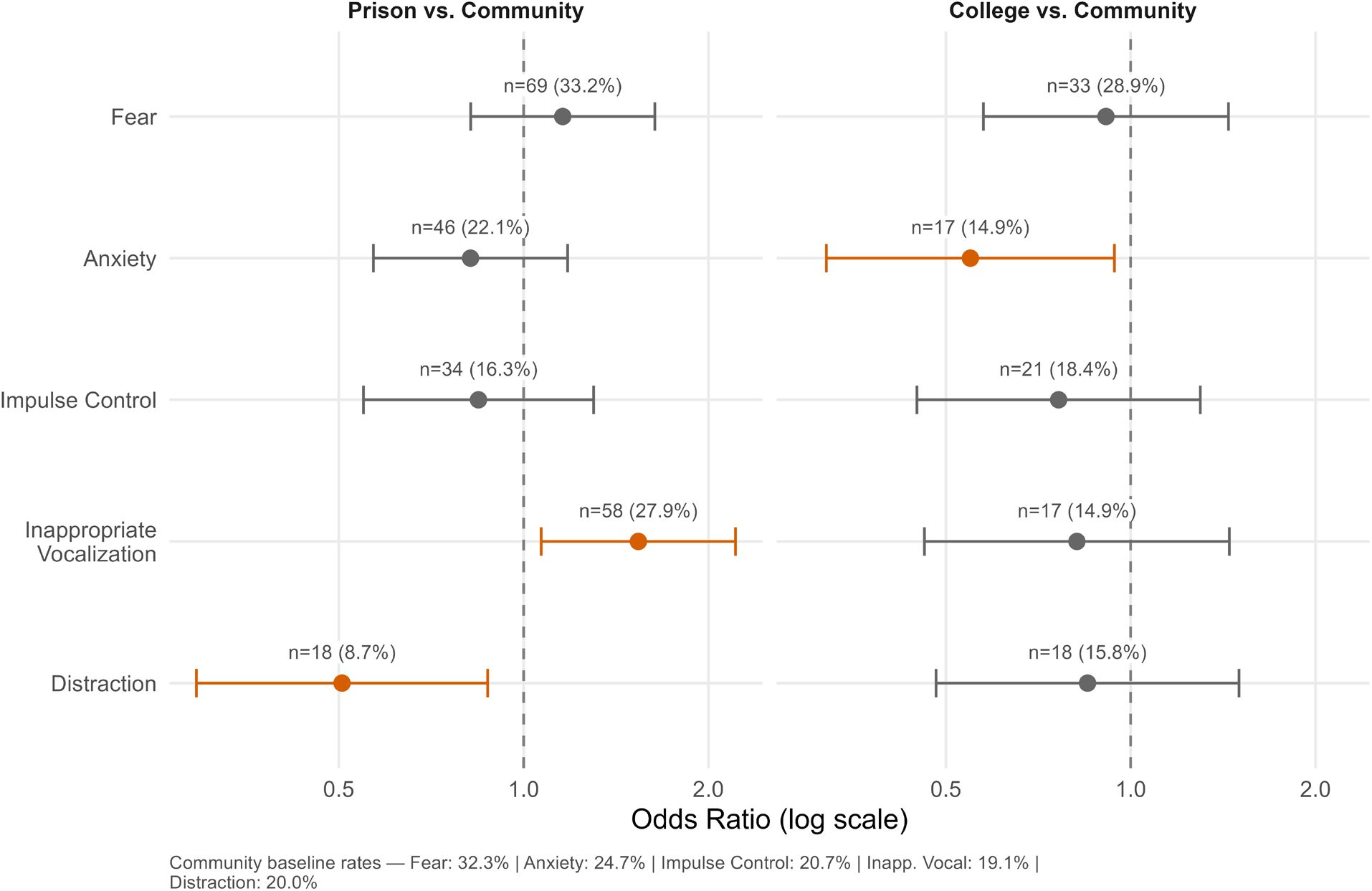
Odds ratios (95% CIs, log scale) for each of the five most common release reasons among released dogs still in the program at 1.2 years (n = 2,204), comparing prison- and college-raised dogs with community-raised dogs. Each reason was modeled separately, adjusted for sex, birth year, regional center, Labrador ancestry, early rear location, and alteration by 1.2 years, with a random intercept for litter. Labels show the number and percentage of prison- or college-raised dogs released for that reason; community-raised rates are shown below the plot. Orange points: uncorrected p < 0.05; none remained significant after Benjamini–Hochberg correction across the 10 contrasts (adjusted p = 0.097; 0.060 including all released dogs; Section 2.5.4).

### 3.4 Within-litter analyses

Within-litter analyses confirmed these patterns (450 split litters; Table 2; Table S8). Compared with their community-raised littermates, college-raised dogs had higher odds of graduating (OR = 1.41, 95% CI [1.05, 1.90], p = 0.021), and both prison- and college-raised dogs had higher behavioral suitability scores (prison b = 0.12, 95% CI [0.02, 0.23], p = 0.019; college b = 0.15, 95% CI [0.03, 0.27], p = 0.017). The prison graduation estimate was similar in direction to the main graduation model, but not significant (OR = 1.25, 95% CI [0.97, 1.61], p = 0.083). Results were similar without adjustment for regional center (college graduation OR = 1.37, p = 0.033; behavioral suitability prison b = 0.18, college b = 0.22, both p < 0.001).

## 4. Discussion

This study’s primary finding was that candidate assistance dogs raised in college clubs had a higher likelihood of graduating than community-raised dogs (about 1 extra graduate per 10 dogs raised), an advantage that held after adjusting for covariates and when college-raised dogs were compared with their community-raised littermates. Prison-raised dogs were intermediate and did not differ significantly from either group. Both college- and prison-raised dogs had higher behavioral suitability scores than community-raised dogs, differences that likewise held within litters. Among released dogs, college- and prison-raised dogs had roughly twice the odds of puppy-stage release. To our knowledge, this is the first study to compare outcomes across community, prison, and college raising models, and to do so among littermates raised under different models.

The higher success rate of college-raised dogs relative to community-raised dogs is somewhat surprising. The limited literature on dogs living on college campuses highlights challenges for companion dogs, including smaller living spaces, longer periods alone, and changes in routine (Willgohs et al., 2023), as well as relatively low investment of time and money in pet care by students (Highfill and Goodman-Wilson, 2017). However, a small study found no behavioral or physiological differences between pet dogs living on and off college campuses (Willgohs et al., 2023), and puppies in a university-based socialization program showed cognitive development similar to community-raised puppies (Salomons et al., 2026). On the other hand, help-seeking and social support are associated with raising practices and puppy behavior, and novice raisers often prefer advice from experienced raisers over professional trainers (Mai et al., 2020; 2021a; b). By providing ready access to experienced peers and mentors, college clubs may encourage help-seeking among relatively inexperienced raisers. Fellow members can also serve as puppy sitters, adding socialization experiences and exposure to multiple handlers, and the club structure may encourage accountability as raisers compare their puppies’ progress. Many college campuses are also microcosms of larger communities that assistance dogs will encounter, concentrating housing, dining, shopping, athletics, entertainment, outdoor spaces, crowds, and traffic in a small area. They offer built-in training goals, such as settling quietly during a lecture and ignoring distractions while crossing campus, that community settings may not offer. Such early positive exposure can reduce later fear and anxiety responses (Rooney et al., 2016), which may contribute to the lower rate of release for anxiety among college-raised dogs. Mai et al. (2021c) proposed that college campuses may offer environments particularly well suited to assistance dog puppy raising; our findings provide some of the first evidence supporting this prediction.

Prison-raised dogs had slightly higher graduation rates than community-raised dogs, but this difference was not statistically significant. However, prison-raised dogs did receive higher behavioral suitability scores than community-raised dogs. This may be because the prison model shares some features with college clubs that may be beneficial to assistance dog raising, including proximity to other raisers, structured protocols, and accountability. Incarcerated raisers may also be able to devote more focused time to training than community raisers with other commitments (Wright et al., 2019). All prison-raised dogs also spend time outside of the prison setting in the community (Johnson and Bruneau, 2019), so this structured alternation between prison and community environments may combine the benefits of consistent daily training with exposure to novel settings. Prison-based training programs have likewise been associated with improved behavior in shelter dogs (Hennessy et al., 2006; Baria-Unwalla et al., 2024; Leonardi et al., 2024). Why this behavioral advantage did not translate into a significant graduation advantage is unclear. The prison graduation estimate was positive, so a modest benefit may have gone undetected, and the behavioral suitability score does not capture every behavior that leads to release.

Indeed, preliminary analyses of release reasons indicated that prison-raised dogs were more often released for inappropriate vocalization, a behavior not included in the behavioral score. One possibility is that prison housing may expose dogs to noise and to other dogs in close quarters, which can trigger and reinforce barking. Conversely, prison-raised dogs were less often released for distraction. Directing attention away from distractors relies on inhibitory control (Diamond, 2013), which can improve with training in dogs (Foraita et al., 2021), and prison programs may provide extensive access to training (Johnson and Bruneau, 2019). Furthermore, although prisons offer a limited range of distractors, they can be crowded and chaotic, providing daily opportunities to train around distractions, whereas community-raised dogs may spend most of their time in a comparatively calmer, quieter home environment.

The higher odds of puppy-stage release among alternative-program dogs do not reflect more releases overall: college-raised dogs graduated at higher rates than community-raised dogs, and prison-raised dogs did not differ. Rather, dogs who were ultimately released tended to be released sooner. This may be because both programs involve closer oversight, so dogs with more severe behavioral challenges may be identified earlier and challenging behaviors may be less tolerated. Group-based raising may also make outliers more apparent. If a dog will ultimately be released, earlier release conserves training resources, and a replacement puppy may be placed quickly in a college club or prison program. However, some early-released dogs might have succeeded with more time or support, and puppy-stage release forgoes later data, such as behavioral evaluations and health screening, that contribute to estimated breeding values.

Apart from raising model, several other factors were associated with graduation and behavioral suitability (Tables S4, S5). Dogs born in 2020 were less likely to graduate than those born in 2017, and dogs born from 2020 onward had lower behavioral suitability scores, possibly reflecting pandemic-related restrictions on socialization or changes in program practices. In addition, dogs with greater Labrador ancestry had higher odds of graduating and higher behavioral suitability scores, but this should not be interpreted as support for breeding Labrador retrievers exclusively since our analyses excluded medical releases. In another, smaller service dog program, Labradors were less often dismissed for behavior than golden retrievers but more often for orthopedic problems, with similar overall graduation rates (Zlotnick et al., 2019). Litter accounted for approximately 10% of the variance in graduation, consistent with shared genetic influences and early environmental factors such as maternal care (Foyer et al., 2016; Bray et al., 2017; Montgomery et al., 2025). In contrast, sex and age at matriculation were not associated with graduation, suggesting organizations may have flexibility in when dogs enter professional training. Similarly, dogs reared to 8 weeks in volunteer homes and at a professionally staffed early development center did not differ in graduation or behavioral suitability, suggesting both are viable options that offer organizations flexibility when volunteers are scarce. Finally, dogs altered by 1.2 years had better outcomes, but this association may not be causal. Any benefit must be weighed against evidence that early or late alteration affects joint disorders and some cancers in Labrador and golden retrievers (Torres de la Riva et al., 2013; Hart et al., 2020), and that very early alteration increases the risk of health-related dismissal in service dogs (Zlotnick et al., 2019), suggesting there may be an optimal window that balances training success and long-term health. This is an important future area of research.

This study has several limitations. Its observational design precludes causal conclusions: although puppies were not assigned to raising models based on temperament, and within-litter comparisons controlled for maternal, early-life, and much genetic variation, unmeasured differences in the dogs or raisers in each program cannot be ruled out. We excluded dogs whose raising history did not fit a single model, including dogs with less than 3 months in prison and dogs co-raised by prison and college programs. As they grow, these hybrid arrangements warrant future study, as do dose-response relationships with time in each program. Trainers who completed behavioral evaluations and recorded release reasons were not always blind to raising model, so expectations could have influenced ratings. Programs within each raising model are also heterogeneous in schedules, staffing, structure, and campus access, so our estimates average across programs. Finally, all dogs came from a single organization, and the findings may not generalize to programs with different breeding, raising, or training practices.

In conclusion, amid a national puppy raiser shortage (Stimpson, 2025), identifying raising models associated with success is important. The higher graduation rates and behavioral suitability of college-raised dogs, and the higher behavioral suitability of prison-raised dogs, suggest that supporting and expanding both models could be a promising strategy for increasing assistance dog availability (although this should be confirmed as programs grow). Future research should examine whether elements of different models can be combined. Campus programs are also expanding to include academic courses in which students train assistance dogs (Demetriou et al., 2025). Although such programs have been evaluated mainly for student outcomes, our results suggest that campus involvement may also benefit the dogs. Finally, building on surveys of college club leadership (Leighton, Rodriguez, and Bray, unpublished data), research with individual raisers could identify the specific practices behind these dogs’ success and offer insights for improving all three raising models.

## Declaration of generative AI and AI-assisted technologies in the manuscript preparation process

During the preparation of this work, the authors used Claude (Claude Opus 5.5, Anthropic; 2026) to assist with identifying relevant literature and summarizing published findings, to improve the readability and language of the manuscript and condense it to meet length requirements, to assist with generating and checking code for statistical analyses in R, and to check the manuscript and supplementary material for internal inconsistencies. After using this tool/service, the authors reviewed and edited the content as needed and take full responsibility for the content of the published article.

## Acknowledgments

We would like to gratefully acknowledge the community and staff of Canine Companions for their assistance throughout this research and for providing access to the data, with particular thanks to Kaylee Latimer, James Dern, Brittney Bashmanns, and Alessandra Ostheimer. We thank Evan MacLean for writing the R code used to derive the behavioral suitability score from trainer evaluations, developed as part of Canine Companions’ estimated breeding value program. We are also grateful to the volunteer community raisers, incarcerated raisers and prison program staff, and college club members who dedicated countless hours to raising future assistance dogs, and whose work made these data possible.

## Data availability statement

The data were provided by Canine Companions and are not publicly available because they contain proprietary program records. De-identified data are available from the corresponding author upon reasonable request, subject to approval by Canine Companions.

## Author contributions (CRediT Taxonomy)

Jenna F. Bryant: Conceptualization, Investigation, Data curation, Writing – original draft, Writing – review & editing

Theadora A. Block: Conceptualization, Investigation, Data curation, Formal analysis, Resources, Project administration, Writing – review & editing

Laura E.L.C. Douglas: Conceptualization, Investigation, Data curation, Resources, Project administration, Writing – original draft, Writing – review & editing

Brenda S. Kennedy: Conceptualization, Resources, Supervision, Writing – review & editing Sarah C. Leighton: Conceptualization, Funding acquisition, Writing – review & editing Kerri E. Rodriguez: Conceptualization, Funding acquisition, Writing – review & editing

Emily E. Bray: Conceptualization, Investigation, Data curation, Methodology, Formal analysis, Supervision, Funding acquisition, Project administration, Visualization, Writing – original draft, Writing – review & editing

## References

1. Amirhosseini, M.H., Serpell, J.A., Bray, E.E., Block, T.A., Douglas, L.E., Kennedy, B.S., Evans, K.M., Freeberg, K., Pettigrew, P., 2025. Prediction of assistance dog training outcomes using machine learning and deep learning models. Appl. Anim. Behav. Sci. 287, 106632. Assistance Dogs International, 2026. 2025 ADI census fact sheet.

2. Baria-Unwalla, P., Morello, G.M., Queiroz, M., Olsson, I.A.S., Vieira de Castro, A.C., 2024. What’s in it for the dogs? Assessing the outcomes of a prison-based dog training program from an animal behavior and welfare perspective. bioRxiv. 10.1101/2024.10.15.618160.

3. Bogaerts, E., Moons, C.P., Van Nieuwerburgh, F., Peelman, L., Saunders, J.H., Broeckx, B.J., 2019. Rejections in an non-purpose bred assistance dog population: Reasons, consequences and methods for screening. PLoS One 14, e0218339.

4. Bray, E.E., Gnanadesikan, G.E., Horschler, D.J., Levy, K.M., Kennedy, B.S., Famula, T.R., MacLean, E.L., 2021. Early-emerging and highly heritable sensitivity to human communication in dogs. Curr. Biol. 31, 3132–3136.

5. Bray, E.E., Levy, K.M., Kennedy, B.S., Duffy, D.L., Serpell, J.A., MacLean, E.L., 2019. Predictive models of assistance dog training outcomes using the Canine Behavioral Assessment and Research Questionnaire and a standardized temperament evaluation. Front. Vet. Sci. 6, 49.

6. Bray, E.E., Sammel, M.D., Cheney, D.L., Serpell, J.A., Seyfarth, R.M., 2017. Characterizing early maternal style in a population of guide dogs. Frontiers in Psychology 8, 175.

7. Dafni, U., 2011. Landmark analysis at the 25-year landmark point. Circulation: Cardiovascular Quality and Outcomes 4, 363–371.

8. Demetriou, C., Lantz, C.D., Henry, K., 2025. Advancing personal and academic growth, community engagement, and skill development through an assistance dog training minor. J. Am. Coll. Health 73, 3740–3747.

9. Diamond, A., 2013. Executive functions. Annu. Rev. Psychol. 64, 135–168.

10. Duffy, D.L., Serpell, J.A., 2012. Predictive validity of a method for evaluating temperament in young guide and service dogs. Appl Anim Behav Sci 138, 99–109.

11. Foraita, M., Howell, T., Bennett, P., 2021. Environmental influences on development of executive functions in dogs. Anim. Cogn. 24, 655–675.

12. Foyer, P., Wilsson, E., Jensen, P., 2016. Levels of maternal care in dogs affect adult offspring temperament. Sci. Rep. 6, 19253.

13. Gnanadesikan, G., Bray, E.E., Levy, K., Horschler, D.J., Hargrave, S., Douglas, L.E., Kennedy, B.S., Watowich, M.M., Snyder-Mackler, N., MacLean, E., 2026. Characterizing the heritability of cognitive and behavioural traits across development in domestic dogs. Royal Society Open Science 13, 241918.

14. Gnanadesikan, G., Bray, E.E., Snyder-Mackler, N., Switzer, L., Stetson, N., Toll, M., Hargrave, S., Horschler, D.J., Douglas, L.E., Block, T., Kennedy, B.S., Levy, K., Watowich, M.M., MacLean, E., In Press. Genetic architecture of cognitive and behavioral traits in dogs reveals broad polygenicity and conserved links to human psychological traits. PLoS Genet.

15. Han, T.M., Flynn, E., Winchell, J., Gould, E., Gandenberger, J., Barattin, D., Tedeschi, P., Morris, K.N., 2018. Prison-based dog training programs: Standard protocol.

16. Hare, E., Joffe, E., Wilson, C., Serpell, J., Otto, C.M., 2021. Behavior traits associated with career outcome in a prison puppy-raising program. Appl. Anim. Behav. Sci. 236, 105218.

17. Hart, B.L., Hart, L.A., Thigpen, A.P., Willits, N.H., 2020. Assisting decision-making on age of neutering for 35 breeds of dogs: associated joint disorders, cancers, and urinary incontinence. Front. Vet. Sci. 7, 548304.

18. Harvey, N.D., Craigon, P.J., Blythe, S.A., England, G.C., Asher, L., 2016. Social rearing environment influences dog behavioral development. J Vet Behav 16, 13–21.

19. Hennessy, M.B., Morris, A., Linden, F., 2006. Evaluation of the effects of a socialization program in a prison on behavior and pituitary–adrenal hormone levels of shelter dogs. Appl. Anim. Behav. Sci. 99, 157–171.

20. Highfill, L., Goodman-Wilson, M., 2017. Pets on campus: best friend or bad decision? Human-Animal Interaction Bulletin 5, 1–12.

21. Hilby, E.K., Rendahl, A., Russenberger, J., Zimmermann, M., Mickelson, J.R., McCue, M.E., 2025. Temporal consistency of behavior trait measurements in guide dogs. Front. Vet. Sci. 12, 1549360.

22. Howell, T.J., King, T., Bennett, P.C., 2015. Puppy parties and beyond: the role of early age socialization practices on adult dog behavior. Veterinary Medicine: Research and Reports 6, 143– 153.

23. International Working Dog Association, 2024. List of all BCL items.

24. Johnson, A., Bruneau, L., 2019. Caring for and about dogs: Animal welfare considerations, in: Jalongo, M.R. (Ed.), Prison Dog Programs: Renewal and Rehabilitation in Correctional Facilities, Springer, Cham, pp. 79–98.

25. Leonardi, R.J., Vick, S.-J., Buchanan-Smith, H.M., 2024. Participation in a prison-based training programme is beneficial for rescue dogs. Animals 14, 1530.

26. MacLean, E.L., Hare, B., 2018. Enhanced selection of assistance and explosive detection dogs using cognitive measures. Front. Vet. Sci. 5, 1–14.

27. Mai, D.L., Howell, T., Benton, P., Bennett, P.C., 2020. Raising an assistance dog puppy— Stakeholder perspectives on what helps and what hinders. Animals 10, 128.

28. Mai, D.L., Howell, T., Benton, P., Bennett, P.C., 2021a. Beyond puppy selection—considering the role of puppy raisers in bringing out the best in assistance dog puppies. Journal of Veterinary Behavior 42, 1–10.

29. Mai, D.L., Howell, T., Benton, P., Bennett, P.C., 2021b. Socialisation, training, and help-seeking–Specific puppy raising practices that predict desirable behaviours in trainee assistance dog puppies. Appl. Anim. Behav. Sci. 236, 105259.

30. Mai, D.L., Howell, T., Benton, P., Lewis, V., Evans, L., Bennett, P.C., 2021c. Facilitators and barriers to assistance dog puppy raisers’ engagement in recommended raising practices. Animals 11, 1195.

31. Marvel, S.J., 2022. Concepts in sterilization. Veterinary Clinics: Small Animal Practice 52, 419– 436.

32. Montgomery, L.I., Krichbaum, S., Smith, J.G., Haney, P., Lazarowski, L., 2025. Effects of maternal care on detection dog behavioral outcomes. Appl. Anim. Behav. Sci. 292, 106818.

33. Rooney, N.J., Clark, C.C., Casey, R.A., 2016. Minimizing fear and anxiety in working dogs: A review. Journal of Veterinary Behavior 16, 53–64.

34. Salomons, H., Ferrans, M., Cusato, C., Moore, K., Woods, V., Bray, E., Kennedy, B., Block, T., Douglas, L., Roberts, A., 2026. Longitudinal evidence for the emergence of multiple intelligences in assistance dog puppies. Anim. Behav. 232, 123410.

35. Serpell, J.A., Duffy, D.L., 2016. Aspects of juvenile and adolescent environment predict aggression and fear in 12-month-old guide dogs. Front Vet Sci 3, 1–8.

36. Stimpson, A., 2025. Sit, stay, say goodbye, The New York Times.

37. Stolzlechner, L., Bonorand, A., Riemer, S., 2022. Optimising puppy socialisation–short-and long-term effects of a training programme during the early socialisation period. Animals 12, 3067.

38. Torres de la Riva, G., Hart, B.L., Farver, T.B., Oberbauer, A.M., Messam, L.L.M., Willits, N., Hart, L.A., 2013. Neutering dogs: effects on joint disorders and cancers in golden retrievers. PloS One 8, e55937.

39. Vaterlaws-Whiteside, H., Hartmann, A., 2017. Improving puppy behavior using a new standardized socialization program. Appl. Anim. Behav. Sci. 197, 55–61.

40. Willgohs, K., Williams, J., Crisostomo, I., Keck, K., Young-Erdos, C., Highfill, L., 2023. College canines: Investigating the behavioral and physiological impacts of various college-housing environments on companion dogs. American Journal of Undergraduate Research 20, 87–95.

41. Wright, B., Jalongo, M.R., Guy, T., 2019. Screening and selecting inmates for program participation, in: Jalongo, M.R. (Ed.), Prison Dog Programs: Renewal and Rehabilitation in Correctional Facilities, Springer, Cham, pp. 123–142.

42. Zlotnick, M., Corrigan, V., Griffin, E., Alayon, M., Hungerford, L., 2019. Incidence of health and behavior problems in service dog candidates neutered at various ages. Front. Vet. Sci. 6, 334.

