## Supplementary Material for "Puppy raising model is associated with assistance dog graduation and behavior ratings, with the strongest advantage among college-raised dogs"

### Contents


Table S1. Raising model effects on graduation across alternative model specifications
Table S2. Graduation model estimates across alternative landmark ages
Table S3. Unadjusted graduation and release outcomes by raising model
Table S4. Full mixed-effects model predicting graduation
Table S5. Full mixed-effects model predicting behavioral suitability score
Table S6. Tipping-point analysis for missing behavioral evaluations
Table S7. Full mixed-effects model predicting puppy-stage release
Table S8. Within-litter comparisons of raising models
Figure S1. Distribution of age at alteration by outcome

***Table S1. Raising model effects on graduation across alternative model specifications***

| Specification | n | Prison vs. Community, OR [95% CI] | p (Prison) | College vs. Community, OR [95% CI] | p (College) |
| --- | --- | --- | --- | --- | --- |
| Main model (landmark sample; altered by 1.2 years) | 4,426 | 1.20 [0.96, 1.50] | 0.113 | 1.49 [1.14, 1.95] | 0.004 |
| Without alteration covariate | 4,426 | 1.20 [0.96, 1.51] | 0.112 | 1.53 [1.16, 2.01] | 0.002 |
| Without alteration covariate, adding dogs missing alteration dates | 4,502 | 1.19 [0.95, 1.50] | 0.129 | 1.55 [1.18, 2.04] | 0.002 |
| Quadratic Labrador ancestry | 4,426 | 1.20 [0.96, 1.50] | 0.104 | 1.49 [1.14, 1.95] | 0.004 |

All models include sex, birth year, regional center, Labrador ancestry, early rear location and a random intercept for litter.

***Table S2. Graduation model estimates across alternative landmark ages***

| Landmark (years) | n | Excluded (released earlier) | Altered by landmark (%) | Altered by landmark, OR [95% CI] | Prison vs. Community, OR [95% CI] | College vs. Community, OR [95% CI] |
|---|---|---|---|---|---|---|
| 1.0 | 4,451 | 18 | 31.6 | 1.33 [1.13, 1.56]<br>$p < 0.001$ | 1.20 [0.96, 1.50]<br>$p = 0.106$ | 1.46 [1.11, 1.90]<br>$p = 0.006$ |
| 1.1 | 4,437 | 32 | 44.2 | 1.50 [1.27, 1.76]<br>$p < 0.001$ | 1.22 [0.97, 1.52]<br>$p = 0.084$ | 1.47 [1.13, 1.92]<br>$p = 0.005$ |
| 1.2 | 4,426 | 43 | 48.4 | 1.66 [1.40, 1.97]<br>$p < 0.001$ | 1.20 [0.96, 1.50]<br>$p = 0.113$ | 1.49 [1.14, 1.95]<br>$p = 0.004$ |
| 1.3 | 4,405 | 64 | 50.1 | 1.63 [1.37, 1.93]<br>$p < 0.001$ | 1.21 [0.96, 1.51]<br>$p = 0.101$ | 1.51 [1.15, 1.98]<br>$p = 0.003$ |
| 1.4 | 4,366 | 103 | 51.6 | 1.59 [1.34, 1.89]<br>$p < 0.001$ | 1.20 [0.96, 1.51]<br>$p = 0.103$ | 1.53 [1.17, 2.01]<br>$p = 0.002$ |

Each row refits the graduation model among dogs still in the program at the landmark age, with alteration status at that age as a covariate. 1.2 years is the primary landmark.

At each landmark, at most two dogs counted as altered by the landmark were altered after, or within the 30 days before, their outcome (none at 1.0 or 1.1 years, one at 1.2 and 1.3 years, two at 1.4 years).

***Table S3. Unadjusted graduation and release outcomes by raising model (n = 4,469)***

| **Characteristic** | **Overall**<br>n = 4,469[1] | **Community**<br>n = 3,746[1] | **Prison**<br>n = 439[1] | **College**<br>n = 284[1] | **p-value**[2] |
|---|---|---|---|---|---|
| **Outcome** | | | | | 0.007 |
| Graduate | 2,222 (50%) | 1,830 (49%) | 227 (52%) | 165 (58%) | |
| Release | 2,247 (50%) | 1,916 (51%) | 212 (48%) | 119 (42%) | |

[1]n (%)

[2]Pearson's Chi-squared test

***Table S4. Odds ratios from the mixed-effects model predicting graduation (n = 4,426 dogs, 777 litters)***

| Term | OR | 95% CI | p-value |
| --- | --- | --- | --- |
| Raising model: College (ref: Community) | 1.49 | [1.14, 1.95] | 0.004 |
| Raising model: Prison (ref: Community) | 1.20 | [0.96, 1.50] | 0.113 |
| Sex: Male (ref: Female) | 0.90 | [0.77, 1.06] | 0.211 |
| Birth year: 2018 (ref: 2017) | 1.38 | [1.04, 1.84] | 0.024 |
| Birth year: 2019 (ref: 2017) | 0.99 | [0.75, 1.31] | 0.957 |
| Birth year: 2020 (ref: 2017) | 0.69 | [0.52, 0.92] | 0.010 |
| Birth year: 2021 (ref: 2017) | 0.83 | [0.63, 1.09] | 0.183 |
| Birth year: 2022 (ref: 2017) | 0.81 | [0.62, 1.05] | 0.115 |
| Birth year: 2023 (ref: 2017) | 0.84 | [0.63, 1.11] | 0.212 |
| Regional center: Region B (ref: Region A) | 1.19 | [0.96, 1.49] | 0.120 |
| Regional center: Region C (ref: Region A) | 0.90 | [0.72, 1.13] | 0.360 |
| Regional center: Region D (ref: Region A) | 1.30 | [1.03, 1.66] | 0.030 |
| Regional center: Region E (ref: Region A) | 0.70 | [0.56, 0.87] | 0.001 |
| Regional center: Region F (ref: Region A) | 0.72 | [0.59, 0.88] | 0.001 |
| Altered by 1.2 years (ref: not yet altered) | 1.66 | [1.40, 1.97] | <0.001 |
| Labrador ancestry (per SD) | 1.41 | [1.30, 1.52] | <0.001 |
| Early rear location: Canine Early Development Center (ref: Breeder caretaker) | 1.11 | [0.89, 1.39] | 0.346 |
| Early rear location: Other (ref: Breeder caretaker) | 0.57 | [0.28, 1.18] | 0.132 |

Model includes a random intercept for litter. Sample: dogs still in the program at 1.2 years.

Labrador ancestry: odds ratio per 1 SD (≈26 percentage points).

A quadratic term for Labrador ancestry did not improve fit ($\chi^2(1) = 3.08$, $p = 0.079$) and was not retained; results were unchanged with it included (Table S1).

***Table S5. Coefficients from the mixed-effects model predicting behavioral suitability score (n = 4,303 dogs, 776 litters)***

| Term | Estimate | 95% CI | p-value |
| --- | --- | --- | --- |
| Raising model: College (ref: Community) | 0.168 | [0.057, 0.280] | 0.003 |
| Raising model: Prison (ref: Community) | 0.140 | [0.047, 0.234] | 0.003 |
| Sex: Male (ref: Female) | 0.063 | [-0.003, 0.129] | 0.061 |
| Birth year: 2018 (ref: 2017) | 0.089 | [-0.029, 0.207] | 0.140 |
| Birth year: 2019 (ref: 2017) | -0.103 | [-0.221, 0.015] | 0.088 |
| Birth year: 2020 (ref: 2017) | -0.312 | [-0.434, -0.191] | <0.001 |
| Birth year: 2021 (ref: 2017) | -0.368 | [-0.485, -0.251] | <0.001 |
| Birth year: 2022 (ref: 2017) | -0.292 | [-0.403, -0.181] | <0.001 |
| Birth year: 2023 (ref: 2017) | -0.136 | [-0.254, -0.017] | 0.025 |
| Regional center: Region B (ref: Region A) | -0.124 | [-0.215, -0.032] | 0.008 |
| Regional center: Region C (ref: Region A) | 0.037 | [-0.055, 0.129] | 0.433 |
| Regional center: Region D (ref: Region A) | 0.129 | [0.030, 0.229] | 0.011 |
| Regional center: Region E (ref: Region A) | 0.199 | [0.108, 0.290] | <0.001 |
| Regional center: Region F (ref: Region A) | -0.021 | [-0.103, 0.061] | 0.617 |
| Altered by 1.2 years (ref: not yet altered) | 0.188 | [0.115, 0.262] | <0.001 |
| Early rear location: Canine Early Development Center (ref: Breeder caretaker) | -0.040 | [-0.135, 0.054] | 0.399 |
| Early rear location: Other (ref: Breeder caretaker) | -0.593 | [-0.882, -0.304] | <0.001 |
| Labrador ancestry (per SD) | 0.120 | [0.068, 0.172] | <0.001 |
| Labrador ancestry (quadratic) | -0.032 | [-0.061, -0.002] | 0.034 |

Higher scores indicate greater behavioral suitability (fewer undesirable behaviors); positive coefficients indicate higher suitability relative to the reference.

Model includes a random intercept for litter. Sample: dogs with an evaluation who were still in the program at 1.2 years.

Labrador ancestry was modeled with linear and quadratic terms (per SD, ≈26 percentage points; LRT for the quadratic term $\chi^2(1) = 4.53$, $p = 0.033$).

***Table S6. Sensitivity of behavioral suitability results to missing evaluations: tipping-point analysis***

| Missing scores imputed as | Imputed score | Prison vs. Community, b [95% CI] | p (Prison) | College vs. Community, b [95% CI] | p (College) |
| --- | --- | --- | --- | --- | --- |
| Median of evaluated released dogs | -0.39 | 0.122 [0.031, 0.212] | 0.008 | 0.162 [0.054, 0.270] | 0.003 |
| 25th percentile of evaluated released dogs | -1.02 | 0.107 [0.016, 0.199] | 0.022 | 0.155 [0.046, 0.265] | 0.006 |
| 10th percentile of evaluated released dogs | -1.56 | 0.095 [0.001, 0.189] | 0.047 | 0.150 [0.037, 0.262] | 0.009 |
| Worst observed score | -4.11 | 0.037 [-0.076, 0.151] | 0.520 | 0.124 [-0.012, 0.259] | 0.075 |
| Worst observed score minus 1 SD | -5.04 | 0.016 [-0.108, 0.139] | 0.804 | 0.114 [-0.034, 0.262] | 0.132 |

Behavioral scores were missing for 123 dogs in the landmark sample, almost all released before evaluation. Each row imputes the same score for all missing dogs and refits the behavioral suitability model.

Higher scores indicate greater behavioral suitability; positive coefficients indicate higher suitability than community-raised dogs.

***Table S7. Odds ratios from the mixed-effects model predicting puppy-stage release among released dogs (n = 2,247 dogs, 709 litters)***

| Term | OR | 95% CI | p-value |
| --- | --- | --- | --- |
| Raising model: College (ref: Community) | 2.17 | [1.02, 4.64] | 0.045 |
| Raising model: Prison (ref: Community) | 2.26 | [1.24, 4.12] | 0.008 |
| Sex: Male (ref: Female) | 0.83 | [0.55, 1.26] | 0.384 |
| Birth year: 2018 (ref: 2017) | 0.86 | [0.41, 1.79] | 0.686 |
| Birth year: 2019 (ref: 2017) | 0.76 | [0.37, 1.58] | 0.465 |
| Birth year: 2020 (ref: 2017) | 0.43 | [0.19, 0.96] | 0.038 |
| Birth year: 2021 (ref: 2017) | 0.51 | [0.24, 1.09] | 0.082 |
| Birth year: 2022 (ref: 2017) | 0.23 | [0.10, 0.54] | <0.001 |
| Birth year: 2023 (ref: 2017) | 0.35 | [0.15, 0.80] | 0.013 |
| Regional center: Region B (ref: Region A) | 1.01 | [0.42, 2.45] | 0.983 |
| Regional center: Region C (ref: Region A) | 1.53 | [0.71, 3.30] | 0.281 |
| Regional center: Region D (ref: Region A) | 2.17 | [1.00, 4.72] | 0.050 |
| Regional center: Region E (ref: Region A) | 1.41 | [0.67, 2.95] | 0.367 |
| Regional center: Region F (ref: Region A) | 3.44 | [1.84, 6.42] | <0.001 |
| Labrador ancestry (per SD) | 0.81 | [0.68, 0.98] | 0.027 |
| Early rear location: Canine Early Development Center (ref: Breeder caretaker) | 0.54 | [0.25, 1.17] | 0.119 |
| Early rear location: Other (ref: Breeder caretaker) | 0.72 | [0.08, 6.17] | 0.764 |

Outcome: released during puppy raising (vs. later in training). Model includes a random intercept for litter.

Labrador ancestry: odds ratio per 1 SD (≈26 percentage points).

***Table S8. Within-litter comparisons of raising models (450 litters split across raising models)***

| Outcome | Covariates | Contrast | Estimate | 95% CI | p |
| --- | --- | --- | --- | --- | --- |
| Graduation (OR) | Sex, alteration by 1.2 years, Labrador ancestry, regional center (primary) | Prison vs. Community | 1.25 | [0.97, 1.61] | 0.083 |
| | | College vs. Community | 1.41 | [1.05, 1.90] | 0.021 |
| | Without regional center | Prison vs. Community | 1.20 | [0.95, 1.52] | 0.125 |
| | | College vs. Community | 1.37 | [1.02, 1.82] | 0.033 |
| Behavioral suitability (b) | Sex, alteration by 1.2 years, Labrador ancestry, regional center (primary) | Prison vs. Community | 0.12 | [0.02, 0.23] | 0.019 |
| | | College vs. Community | 0.15 | [0.03, 0.27] | 0.017 |
| | Without regional center | Prison vs. Community | 0.18 | [0.08, 0.27] | $<0.001$ |
| | | College vs. Community | 0.22 | [0.10, 0.34] | $<0.001$ |

Graduation: conditional logistic regression with litter as strata ($n = 2,857$ dogs; 402 litters with mixed outcomes contributed information). Behavioral suitability: linear model with litter fixed effects ($n = 2,769$ dogs); higher values indicate fewer undesirable behaviors. Primary estimates are also shown in Table 2.

Litter-constant factors (dam, prenatal and maternal environment, early rear location, birth year) are controlled by design. 28% of split litters had multiple sires; Labrador ancestry, which varied within 8% of split litters, is included as a covariate.

Regional center was included as a covariate because it varies within litters (98% of split litters spanned more than one region). Because prison and college programs are unevenly distributed across regions, regional center is partly associated with raising model within litters; models without regional center are therefore shown as a sensitivity analysis.

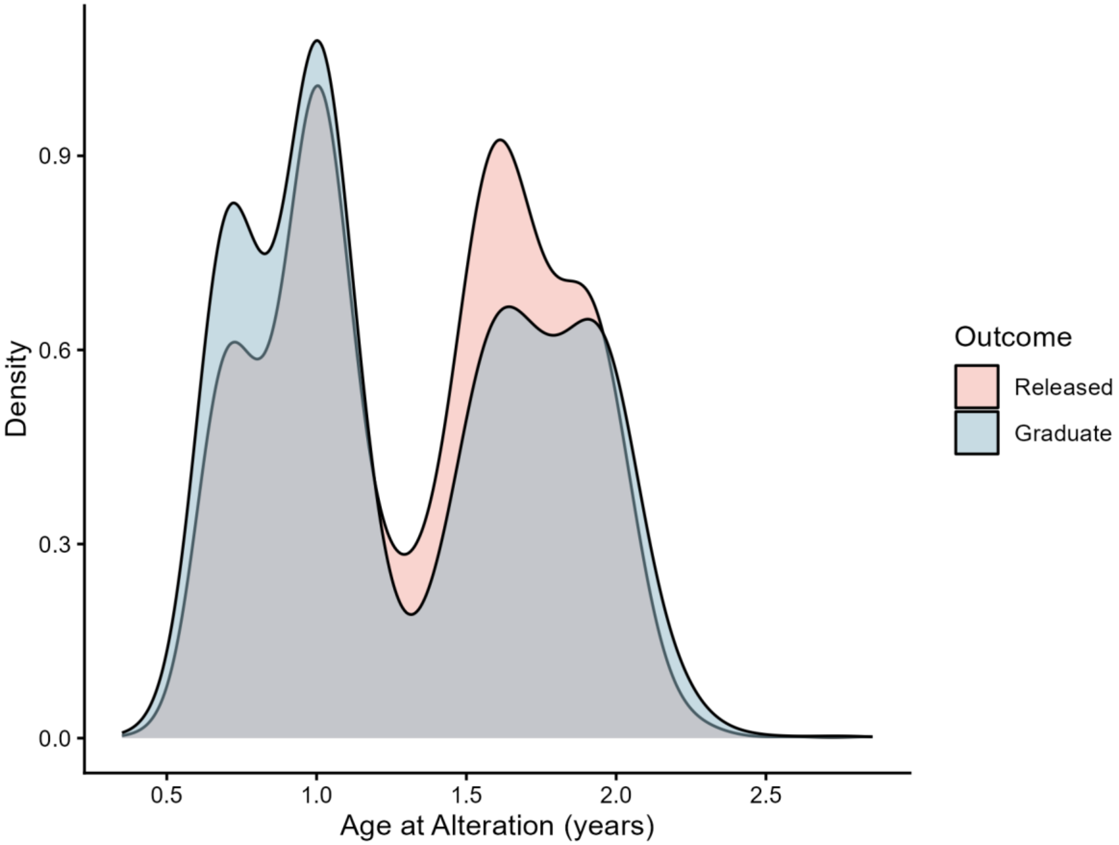


Figure S1. Distribution of age at alteration among graduates and released dogs (n = 4,469). Released dogs are over-represented at approximately 1.3 to 1.7 years, where many alterations coincide with the release decision (see Section 2.5.1).
